# Long-range inverted repeats reveal an underappreciated layer of symmetry across primate genomes

**DOI:** 10.64898/2026.12.15.773954

**Authors:** Archit Patil, Akshatha Nayak, Ilias Georgakopoulos-Soares

## Abstract

Inverted repeats (IRs) contain two DNA sequences in reverse-complementary orientation, separated by a spacer that can range from zero to millions of bases. IRs with short spacers are well studied for their ability to form hairpins and cruciforms that contribute to genomic instability, whereas imperfect IRs with large spacers remain poorly understood. Their detection is challenging as conventional algorithms become increasingly expensive with the separation between repeat arms, with this challenge exacerbated in repetitive DNA. We present DW-IRF, a scalable, parallelizable algorithm for detecting imperfect IRs across large genomic distances. In the complete human T2T-CHM13 genome, IR arms of at least 1 kb covered 15.2% of the genome, compared with 10.8% in hg38, and were particularly abundant in repetitive regions. In cancer genomes, structural variants with breakpoints in opposite arms of the same IR showed 67-fold enrichment relative to chromosome-preserving shifted controls. Across 4,738 germline inversions from 231 human genomes, an average of 54% had breakpoints in opposite arms of the same IR, a 646-fold enrichment over a spatial null model. The breakpoints also occurred at nearly identical relative positions along the two arms, with a typical positional discrepancy of less than 1% of arm length compared with 27% under the null model, supporting a role for inverted homology in the formation of human genomic inversions. We also analyzed six nonhuman primate telomere-to-telomere genome assemblies, where IR arms covered 14.4-23.3% of their genomes. Comparisons of corresponding genomic regions revealed both conserved IRs with substantially different spacer lengths and changes in the orientation and arrangement of homologous sequences. These findings establish long-range IRs as a widespread feature of primate genomes and support a role for distant inverted repeats in human genome rearrangements.

## Introduction

Inverted repeats are widespread across both prokaryotic and eukaryotic genomes (Chantzi et al. 2026) and have been linked to a wide range of functions (Chantzi et al. 2026; Voineagu et al. 2008). Their sequence symmetry enables the formation of non-B DNA structures, including hairpins and cruciforms, which can impact DNA replication, transcription, repair, and recombination and can promote genomic instability (Polleys and Freudenreich 2021; Vasquez and Wang 2013; Lu et al. 2015). Nevertheless, the majority of studies have focused on short inverted repeats with perfectly or near-perfectly complementary arms, which can form hairpins or cruciforms (Lu et al. 2015; Chantzi et al. 2026; Georgakopoulos-Soares et al. 2018; Buisson et al. 2019; Zou et al. 2017). In contrast, long-range (large spacer) imperfect inverted repeats cannot fold into DNA hairpins or cruciforms, but they can provide long tracts of homology for recombination, gene conversion, inversions, and other forms of structural variation (Skaletsky et al. 2003; Hallast et al. 2026; Moreira-Pinhal et al. 2026; Dittwald et al. 2013).

Multiple large inverted repeats have been reported in the human genome. Using Inverted Repeats Finder, Warburton and colleagues identified 22,624 inverted repeats across the human genome. These had arm lengths ranging from 25 base pairs (bps) to more than 100 kilobase pairs (kb), shared at least 75% sequence identity, and contained spacers of up to 100 kb. Among them were 166 large inverted repeats with arms longer than 8 kb and at least 75% sequence identity between arms (Warburton et al. 2004). Large inverted repeats were disproportionately represented on the sex chromosomes; for instance, the male-specific region encompassed eight massive near-perfect palindromes, with arm-to-arm identities exceeding 99.9%. The largest of them, P1, spans approximately 2.9 Mb and contains arms with 99.97% sequence identity, demonstrating that megabase-scale palindromic structures can be maintained in the human genome (Skaletsky et al. 2003).

Long inverted repeats can provide substantial tracts of homology for recombination and can promote complex genome rearrangements. Wang and Leung identified 2,551 long inverted repeats predicted to form stable stem-loop structures in the human genome. Many occurred in long introns, illustrating that large, imperfect IRs also occur within genes (Wang and Leung 2009). Additionally, long inverted repeats have been linked to genomic instability (Lobachev et al. 2000), human disease (Kuroda-Kawaguchi et al. 2001) and recombination (Lobachev et al. 1998; Waldman et al. 1999; Lange et al. 2013, 2009). Importantly, the biological roles of inverted repeats are not restricted to closely spaced repeats capable of forming local hairpin or cruciform structures. Carvalho et al. implicated inverted repeats separated by more than 300 kb in complex human genomic rearrangements, including duplication-inverted triplication-duplication structures consistent with homology-driven template switching and break-induced replication (Carvalho et al. 2011). This finding illustrates how widely separated inverted repeat arms can provide a substrate for rearrangements over hundreds of kilobases.

The functional importance of long palindromic architectures is further illustrated by the human Y chromosome, where large inverted repeats encompass multicopy gene families and undergo frequent arm-to-arm gene conversion, a process thought to maintain sequence identity between palindrome arms and influence the evolution of Y-linked genes (Skaletsky et al. 2003; Rozen et al. 2003).

However, these previous studies were limited both by the computational difficulty of existing algorithms to accurately detect very long inverted repeats with spacers beyond approximately 500 kb and by incomplete representation of highly repetitive regions in the human reference genome. Earlier genome-wide analyses generally restricted searches to much shorter spacer lengths, ranging from a few kilobases to at most 500 kb (Warburton et al. 2004; Wang and Leung 2006; Wang and Huang 2017), and they often explicitly excluded repetitive sequences. For example, the original genome-wide IRF analysis masked known repetitive elements before repeat detection and excluded IRs located in unfinished or unassembled regions (Warburton et al. 2004). This limitation was particularly consequential because approximately 8% of the human genome remained unresolved in GRCh38, including centromeric satellite arrays, recent segmental duplications, and other highly repetitive regions (Nurk et al. 2022). Such regions are especially likely to contain large duplicated and inverted-repeat architectures.

The advent of telomere-to-telomere (T2T) human genome assemblies now enables systematic sequence-based analysis of these previously inaccessible regions. The complete T2T reference resolved centromeres, segmental duplications, and other repeat-rich regions that had been absent or incompletely represented in previous assemblies (Nurk et al. 2022; Vollger et al. 2022). Similarly, the complete T2T-Y assembly resolved previously inaccessible sequence and structural variation within the highly repetitive ampliconic regions of the Y chromosome (Rhie et al. 2023). Multiple nonhuman primate T2T genomes have also been generated, providing insights into the diversity, evolution, and structural plasticity of repetitive sequences throughout the primate lineage (Makova et al. 2024; Yoo et al. 2025). Together, these advances provide the first opportunity to systematically characterize long inverted repeats across complete human and non-human primate genomes, including regions that were inaccessible to earlier genome-wide surveys.

Here, we developed distance-windowed Inverted Repeats Finder (DW-IRF), which restricts candidate detection to selected ranges of genomic separation while retaining IRF’s alignment-based extension. Applying DW-IRF to the T2T-CHM13v2 human reference, we found that IR arms cover 15.2% of the genomic sequence, compared with 10.8% in hg38, a difference of 140.9 Mb in detected IR-arm sequence. The arms were particularly abundant in repetitive and intergenic regions and covered nearly three-quarters of the complete Y chromosome. The association with human structural variation was strongest when both breakpoints occupied opposite arms of the same IR. This configuration occurred in an average of 54% of germline inversions per individual, 646-fold above the expectation from chromosome-preserving shifts that accounted for breakpoint callability. Paired breakpoints often occupied corresponding relative positions along the arms. Finally, complete genomes from six nonhuman primate species show similarly extensive IR coverage, ranging from 14.4% to 23.3%, while individual loci reveal both conserved and extensively remodeled architectures. Together, these results identify large inverted repeats as a pervasive and evolutionarily dynamic layer of genome organization with a strong association with structural rearrangement.

## Results

### DW-IRF enables scalable detection of long-range IRs

Inverted Repeats Finder (IRF) identifies candidate inverted repeats by clustering short reverse-complementary seed matches that support a common center of symmetry. Candidates with sufficient evidence are then verified and extended using dynamic programming (Warburton et al. 2004). Searching for IRs with larger spacers is computationally expensive because IRF considers seed matches across all shorter separations, while repetitive regions generate many overlapping candidates that require costly alignments. However, detecting an IR does not require seed evidence across its entire length, and a sufficiently supported portion of the repeat can initiate an alignment that extends beyond the region used to identify the candidate. We used this property to develop DW-IRF, which restricts candidate discovery to a narrow window of seed separations centered on a selected distance. Sweeping this window across distances allows DW-IRF to search for IRs with a broad range of arm and spacer lengths, while individual sweeps can run in parallel (**Fig. 1a**). Early filtering, suppression of redundant candidate groups and shared caching further reduce repeated alignments in highly repetitive regions.

**Figure 1.**
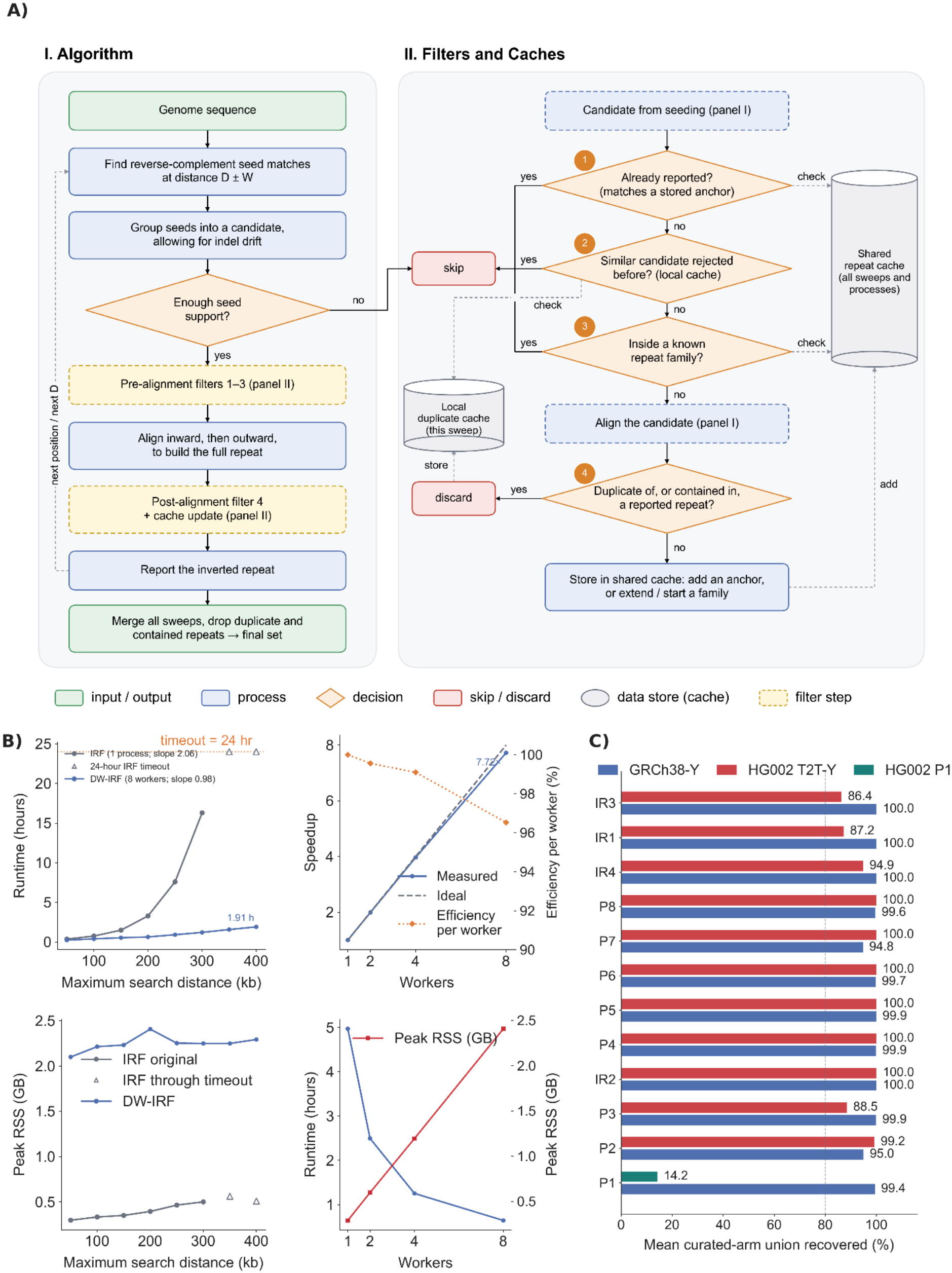
Distance-windowed detection of long IRs, validation and computational performance. **A)** Reverse-complementary seeds within a restricted window of separations identify candidates for alignment and extension. The accompanying flowchart shows candidate filtering and reuse of previously detected repeats. **B)** Wall time and peak memory on HG002 T2T-Y for single-process IRF and eight-worker DW-IRF across tested maximum search distances of 50–400 kb. IRF reached the 24-hour runtime cutoff at 350 and 400 kb. The worker-scaling plots show speedup, efficiency, elapsed time, and memory at a 200-kb maximum search distance. **C)** Mean of the two annotated arm fractions recovered for palindromes P1-P8 and IR1-IR4 in GRCh38-Y and HG002 T2T-Y using reference-specific annotated or corresponding arm intervals (Skaletsky et al. 2003; Rhie et al. 2023).

We benchmarked DW-IRF against the original IRF (non-parallelizable on a single chromosome) on the repeat-rich T2T-CHM13 Y chromosome, increasing the maximum search distance from 50 to 400 kb. Across this range, IRF runtime increased approximately quadratically with search distance (fitted exponent 2.06), whereas eight-worker DW-IRF showed nearly linear growth (exponent 0.98; **Fig. 1b**). IRF required 16.3 hours at 300 kb and reached the 24-hour limit at 350 and 400 kb. DW-IRF completed the 400-kb search in 1.91 hours. DW-IRF also scaled efficiently across workers. At 200 kb, eight workers achieved a 7.72-fold speedup over one worker, corresponding to 96.5% parallel efficiency (**Fig. 1b**).

To test whether restricting the seed search compromised IR recovery, we inserted imperfect IRs into a random sequence and an hg38 chromosome 21-derived background. Each background contained 192 planted IRs with varying arm lengths, spacer lengths, and sequence imperfections. Both DW-IRF and the original IRF recovered all 192 insertions in each background. We also compared the genome-wide T2T-CHM13 catalogue against 12 previously characterized Y-chromosome palindromes and inverted repeats (Skaletsky et al. 2003; Rhie et al. 2023). DW-IRF recovered 86-100% of the annotated arm sequences for 11 of these loci (**Fig. 1c**).

P1 was a notable exception. Although its approximately 1.5-Mb arms form an inverted repeat in GRCh38, DW-IRF recovered only 14.2% of the annotated P1 arms as an IR in T2T-CHM13 (**Fig. 1c**). Examining the corresponding sequences revealed approximately 1.4 Mb of *direct-orientation* homology in T2T, rather than the inverted arrangement found in GRCh38. We therefore examined P1 across 115 Y-chromosome haplotypes from the Human Pangenome Reference Consortium (HPRC) (Liao et al. 2023). Among the 28 haplotypes with a resolved inverted or direct configuration, 26 supported an inverted configuration, while only two showed a direct-repeat arrangement. This discrepancy is consistent with a recently characterized polymorphic inversion involving the arms of this inverted repeat in HG002 (Rhie et al. 2023; Hallast et al. 2026), which means that the reduced recovery of P1 reflects biological variation in repeat architecture rather than a limitation of the algorithm.

### Long inverted repeats are widespread across the human genome

Using DW-IRF, we mapped long inverted repeats across the T2T-CHM13v2 and hg38 human reference genomes. The T2T search produced 12.9 million IRs, many of which overlapped. After merging overlapping arm intervals, IRs covered 474.6 Mb, or 15.22% of the nuclear genome (**Fig. 2a**). Excluding repeats with spacers shorter than 1 kb barely changed this coverage, reducing it to 15.21%. Although their median arm length was only 1.77 kb, the median spacer was 34.6 Mb. Long-distance reverse-complementary sequence relationships therefore account for a substantial fraction of the human genome.

**Figure 2.**
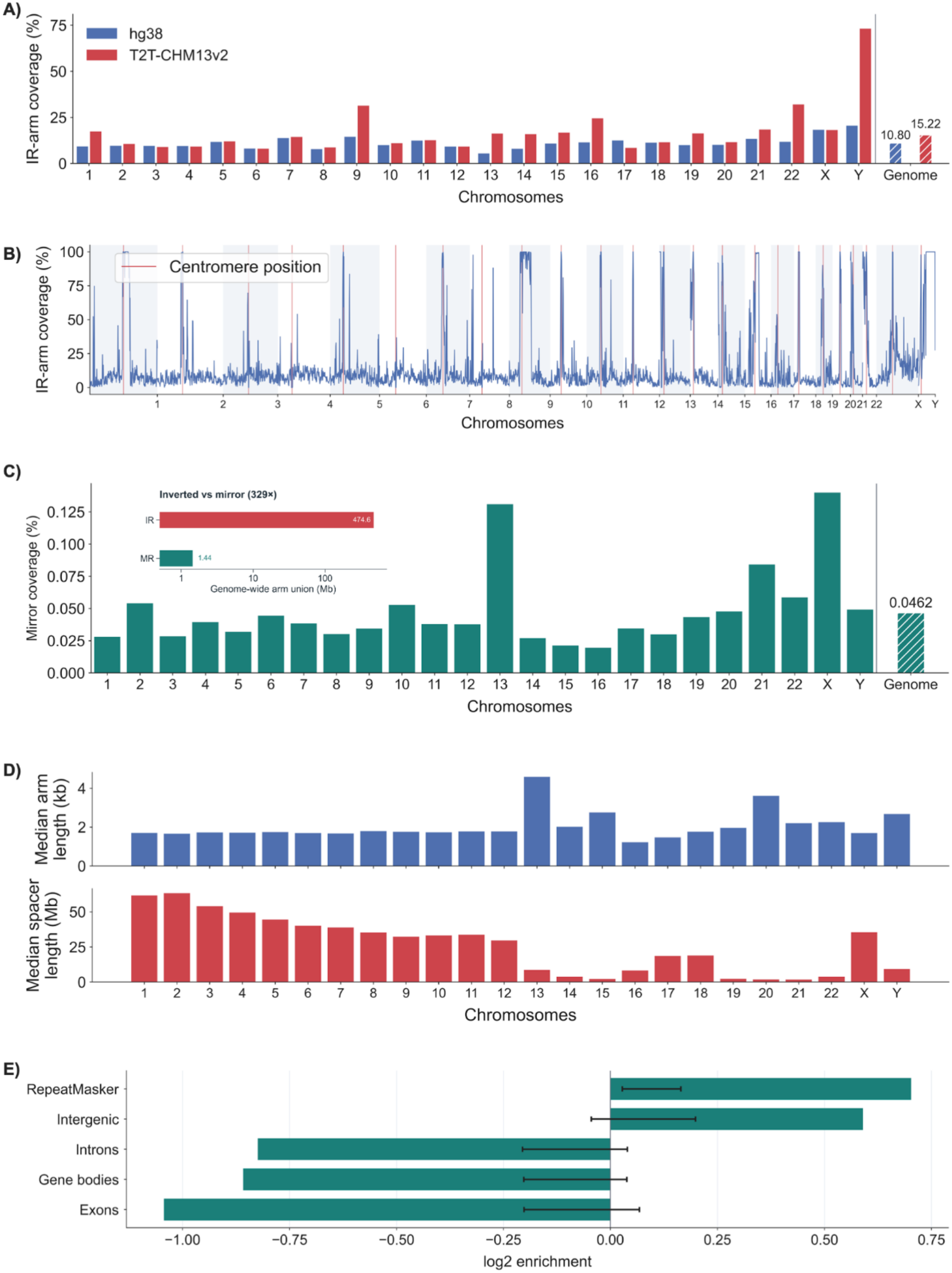
Genome-wide coverage, chromosomal distribution, and structural characteristics of inverted repeats in T2T-CHM13v2 and hg38. **A)** Chromosome-specific and genome-wide inverted-repeat (IR) arm coverage in the T2T-CHM13v2 and hg38 reference assemblies. Applying a minimum spacer-length threshold of ≥1,000 bp to the T2T-CHM13v2 catalogue retained 12,882,439 of 12,883,974 IR calls, corresponding to 15.207% genome coverage by IR arms. **B)** Genome-wide landscape of IR-arm coverage in T2T-CHM13v2, calculated in non-overlapping 1-Mb genomic windows and displayed along individual chromosomes. Active centromere positions are indicated to provide positional context for regional patterns of IR enrichment and depletion. **C)** Genome-wide mirror-repeat (MR) coverage, providing a complementary view of repetitive sequence organization alongside the inverted-repeat landscape. The inset compares total IR and MR arm coverage. **D)** Chromosome-specific median IR-arm and spacer lengths, summarizing the structural characteristics of the retained IR catalogue and their variation among chromosomes. **E)** Log₂ enrichment across RepeatMasker regions, intergenic regions, introns, genic regions, and exons. Whiskers represent the central 95% reference range from 1,000 chromosome-preserving circular shifts.

The two human reference assemblies also differed substantially. IR arms covered 333.7 Mb (10.80%) of hg38, compared with 474.6 Mb (15.22%) of T2T-CHM13v2, a 42% increase in detected IR-arm sequence relative to hg38 (**Fig. 2a**). This difference likely reflects, in part, the more complete representation of centromeres and other highly repetitive regions in T2T, although sequence and structural differences between the assemblies may also contribute.

IR coverage varied widely among chromosomes, from 8.0% on chromosome 6 to 73.2% on chromosome Y (**Fig. 2a**). High coverage was not limited only to the repeat-rich Y chromosome, with IR arms occupying approximately one-third of chromosomes 9 and 22. The distribution was uneven within chromosomes, with some 1-Mb windows approaching complete IR-arm coverage. Many of these hotspots occurred near centromeres, while others were located elsewhere in the genome (**Fig. 2b**).

To assess whether this abundance extended to other forms of sequence symmetry, we also searched for mirror repeats, whose arms are related by sequence reversal without complementation. The search identified 26,186 mirror repeats covering just 1.44 Mb, approximately 330-fold less genomic sequence than inverted-repeat arms (**Fig. 2c**). The extensive coverage detected by DW-IRF is therefore characteristic of reverse-complementary rather than reversal-only sequence relationships. Median arm lengths varied from 1.22 kb on chromosome 16 to 4.59 kb on chromosome 13, while median spacer lengths varied nearly 35-fold, from 1.81 Mb on chromosome 21 to 63.29 Mb on chromosome 2 (**Fig. 2d**). Long IRs therefore vary considerably in both abundance and structure across the human genome.

### Long inverted repeats are enriched in repetitive, intergenic regions

IR arms were unevenly distributed between genes and intergenic sequences. Gene bodies comprise 53.0% of T2T-CHM13v2 but account for only 29.2% of IR-arm bases, corresponding to 0.55 times their genomic representation. Both exons and introns were depleted, whereas intergenic regions were 1.51-fold enriched (**Fig. 2e**). These associations exceeded expectations from 1,000 chromosome-preserving circular shifts of the IR-arm intervals (empirical P = 0.001).

Repetitive DNA accounted for much of the detected IR sequence: 88.6% of IR-arm bases overlapped annotated repeats, compared with 54.4% of the genome. However, repeat families differed substantially in their enrichment. L1 elements were enriched approximately two-fold and accounted for one-third of all IR-arm bases, whereas L2 elements, despite belonging to the same LINE class, occurred at 0.15 times their genomic representation. Satellite sequences showed particularly strong enrichment (5.26-fold), accounting for 27.7% of IR-arm bases (**Supplementary Fig. S1a, b**). Unlike L1, Alu elements were depleted within long IR arms (0.36-fold), likely reflecting in part their length of approximately 300 bp. Consistent with this, Alu was enriched 1.97-fold in an independent catalogue that included arms as short as 200 bp and was depleted when the same catalogue was restricted to arms of at least 1 kb (Fernandez-Luna et al. 2025). This length-dependent enrichment pattern was observed across both sequence identity groups (**Supplementary Fig. S1c**).

L1-associated arms were typically short, with median lengths of about 1.4-1.9 kb across subfamilies. For L1HS, a single annotated copy occupied at least half of the arm in 94% of arm occurrences. Nevertheless, arms up to 5 kb accounted for 90% of those occurrences and 54% of the unique sequence covered by L1HS-associated arms **(Supplementary Fig. S2d)**. L1PA4 illustrates the distinction between the span of these IRs and the amount of focal sequence they contain. Its associated arms covered 48.4 Mb after merging, of which 36.5% was annotated as L1PA4. Full-arm sequence alignments confirmed L1-derived homology in both recent and older subfamilies. Younger subfamilies contributed disproportionately to the catalogue, consistent with greater preservation of detectable L1 sequence (**Supplementary Fig. S2a-c**) (Khan et al. 2006).

### Somatic mutations are enriched in IR arms across cancer types

The widespread distribution of long IRs raises the question of whether they are associated with genomic mutation frequencies. Across 830.2 million small-mutation records from The Cancer Genome Atlas (TCGA), 15.94% overlapped IR arms, compared with 10.80% genomic coverage by arms in hg38 (1.48-fold enrichment). The overlap exceeded the genome-wide expectation in 23 of 25 tissue groups (**Fig. 3a**).

**Figure 3:**
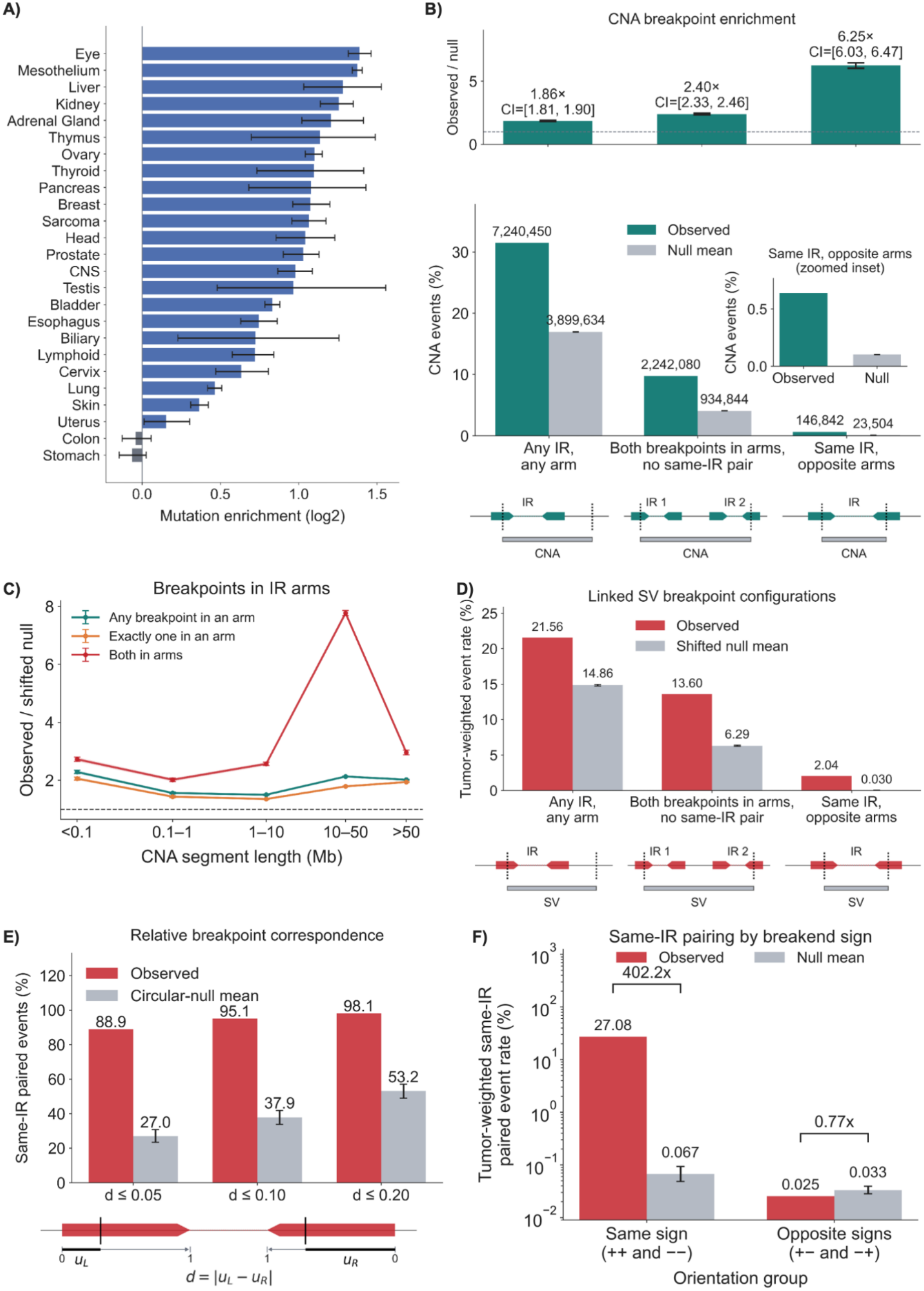
Enrichment of somatic mutations, copy number alterations, and structural variants at inverted repeats in TCGA cancers. **A)** log2-scale enrichment for small mutations (SNV/indels) for TCGA mutations. Whiskers indicate 95% patient-block bootstrap confidence intervals. **B)** CNA enrichment across 3 categories: at least 1 breakpoint in any IR arm, both breakpoints in non-paired IR arms, both breakpoints in opposite arms of the same IR. Ratio whiskers indicate 95% patient-block bootstrap confidence intervals with the null mean fixed, and frequency whiskers indicate the central 95% shift range. **C)** Enrichment of CNA segments with at least one, exactly one, or both breakpoints within IR arms, stratified by CNA segment length. Shaded intervals and whiskers indicate 95% patient-block bootstrap confidence intervals. **D)** Observed and shifted tumor-weighted SV frequencies for the three breakpoint categories described in B. **E)** Fractions of SVs with breakpoints in opposite arms of the same IR having normalized positional discrepancies of at most 0.05, 0.10 and 0.20. **F)** Observed and shifted-null frequencies of same-IR paired breakpoints among intrachromosomal SVs, stratified by breakend orientation. Same-sign junctions (++ or −−) are compatible with inversions, although orientation alone does not establish the SV class. Whiskers in D–F indicate the central 95% range of circular-shifted estimates.

Short, closely spaced inverted repeats can promote genomic instability through hairpin and cruciform formation (Lu et al. 2015). Such local structures are less plausible when the arms are separated by megabases, but homology between distant arms may still be relevant to larger rearrangements. We investigated this possibility using 23.0 million TCGA copy-number alteration (CNA) segments. Segments with at least one boundary in an IR arm were enriched 1.86-fold relative to circular shifts within the sample and chromosome. Enrichment increased to 2.40-fold for segments with both boundaries in arms but without a same-IR match. It was strongest when the two boundaries occupied opposite arms of the same IR: 146,842 segments met this criterion, a 6.25-fold enrichment (empirical P = 0.001, **Fig. 3b**). The much stronger association with paired arms indicates that CNA boundary locations are related to the arrangement of individual IRs, not simply to the presence of repetitive sequences.

The broader category of segments with both boundaries in arms, including boundaries in different IRs, reached 7.77-fold enrichment at segment lengths greater than 10 Mb and up to 50 Mb (**Fig. 3c**). In that size range, enrichment specifically for opposite arms of the same IR was 21.8-fold. Only 24 segments longer than 50 Mb met the same-IR criterion.

We asked whether boundaries in opposite arms also fell at corresponding relative positions. We measured the distance of each boundary from the outer end of its arm as a fraction of that arm’s length and defined the offset, *d*, as the absolute difference between those fractions. Among same-IR CNAs, 38.0% had *d* ≤ 0.05, compared with 27.0% under circular shifts (empirical P = 0.001). CNA segment boundaries provide approximate locations for molecular junctions.

Linked somatic structural-variant (SV) breakpoints provided a more direct way to examine the relationship between both endpoints of a rearrangement. Across 2.34 million SVs from 5,387 TCGA tumors, events with at least one breakpoint in an IR arm were enriched 1.45-fold relative to callset- and chromosome-preserving circular shifts. When both breakpoints occupied opposite arms of the same IR, enrichment rose to 67.3-fold: 2.04% of tumor-weighted events had this configuration, compared with 0.030% under shifts (empirical P = 0.001; **Fig. 3d**).

The paired SV breakpoints also tended to occur at remarkably similar positions within their respective arms. Nearly 89% of same-IR events, after weighting tumors equally, had a normalized homologous offset of d ≤ 0.05, compared with 27.0% under circular shifts (empirical P = 0.001; **Fig. 3e**). This correspondence was stronger than for CNA boundaries.

Breakpoint orientation provided another distinction. The paired-BED format records the strand sign of each breakend. Junctions with the same sign at both ends (++ or −−) are compatible with inversions, although the signs alone cannot be used to classify an event definitively. Among intrachromosomal junctions, same-IR enrichment was concentrated in the same-sign group (402-fold versus 0.77-fold for opposite signs; **Fig. 3f**). The magnitude of the association was sensitive to breakpoint quality due to the fact that TCGA data uses a less complete genome reference than T2T.

### Germline inversions are strongly associated with paired IR arms

Germline inversions from the Human Pangenome Reference Consortium provide a more direct test of the paired-arm association, as these rearrangements are explicitly classified without relying on breakpoint orientation. In a separate analysis of 230 HPRC individuals, the density of germline SNVs was 1.50-fold higher within IR arms than outside them, with enrichment observed across 21 of 22 autosomes and all six substitution classes (**Fig. 4a–c**).

**Figure 4.**
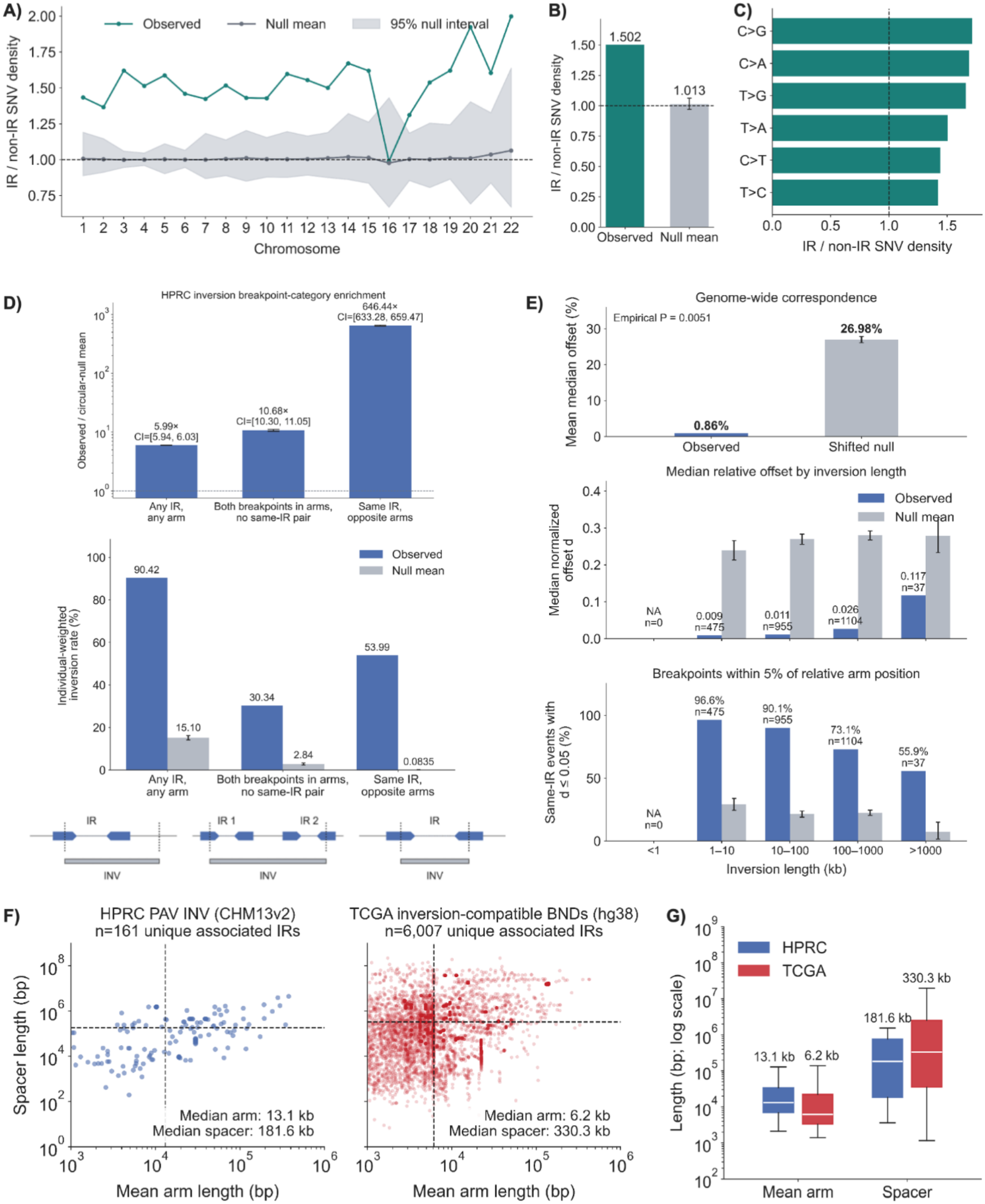
Germline SNV density and inversion breakpoint geometry. **A-C)** The ratio of SNV density per callable base inside versus outside IR arms in 230 individuals, by autosome **(A)**, across all autosomes (B), and by substitution class **(C). Gray shading in A and whiskers in B represent the central 95% shifted-null range. D)** Inversion breakpoint overlap in 231 individuals, shown as observed and shifted individual-mean frequencies and their ratios for the three categories in Fig. 3b. Ratio intervals are 95% individual-block bootstrap intervals with the null mean fixed. Whiskers on shifted rates show the central 95% of the shift distribution. **E)** Mean individual-level median normalized offset for same-IR paired inversions across all lengths (top) and by inversion length (middle), and the fraction of same-IR pairs with *d* ≤ 0.05 by inversion length. Observed paired counts are shown, and uncertainty on the conditional null mean reflects Monte Carlo error. **F, G)** Arm and spacer lengths of distinct catalogue IRs associated with HPRC inversions in T2T-CHM13v2 or TCGA same-sign junctions in hg38, shown jointly **(F)** and as marginal distributions **(G)**. Dashed crosshairs indicate medians. Boxplots show interquartile ranges with whiskers based on the 5th and 95th percentiles.

We examined 4,738 autosomal inversion records with breakpoints across 231 individuals. On average, 54.0% of inversions per individual had breakpoints in opposite arms of the same IR, compared with 0.0835% under shifts that preserved chromosome, inversion length, and breakpoint callability, corresponding to a 646-fold enrichment (**Fig. 4d**). This association was substantially stronger than the enrichment for inversions with at least one breakpoint in an IR arm (5.99-fold). The same inversion can recur across callsets. When similar records were grouped into 886 approximate alleles, 428 (48.3%) had an opposite-arm match in at least one record.

If an inversion is causally related to IRs, its boundaries should often fall at corresponding positions along the arms. Among inversions with breakpoints in opposite arms of the same IR, the median positional discrepancy averaged 0.86% of arm length across individuals, compared with 26.98% under the shifted null model (**Fig. 4e**), although shifted records yielded only about four paired events per iteration genome-wide, limiting size-specific comparisons.

The paired-arm association persisted across breakpoint-confidence criteria, and positional correspondence persisted after accounting for recurrent inversion alleles. The association was also reproduced across different variant detection methods and independent inversion datasets (**Supplementary Fig. S3**).

IRs associated with germline inversions and same-sign somatic junctions spanned a broad range of arm and spacer lengths, with germline inversion-associated IRs exhibiting longer median arms (13.1 versus 6.2 kb) and shorter median spacers (181.6 versus 330.3 kb) (**Fig. 4f, g**). Together, these findings demonstrate that the association between inverted homology and genomic rearrangements extends across diverse IR architectures.

### Long inverted repeats are abundant across primate genomes but vary in structure

Despite the overall depletion of IR arms within genes, genes of primate origin showed 1.70-fold enrichment, with the association persisting after accounting for gene-body length. Within genes, IR arms also exhibited lower evolutionary conservation than their intervening spacers (**Supplementary Fig. S4**).

The widespread occurrence of long-range IRs in the human genome raises the question of whether their abundance is unique to humans or reflects a broader feature of primate genome architecture. To investigate this, we applied DW-IRF to complete, telomere-to-telomere genome assemblies of chimpanzee, bonobo, gorilla, Sumatran orangutan, Bornean orangutan and siamang (Yoo et al. 2025). Across these six genomes, IR arms covered 14.4-23.3% of genomic sequence, compared with 15.2% in humans (**Fig. 5a**). The extensive IR coverage of the human genome is therefore not unique to our species. Across all seven assemblies, the Y chromosome exhibited the highest IR-arm coverage, while arm and spacer length distributions varied considerably among species (**Supplementary Fig. S5**).

**Figure 5.**
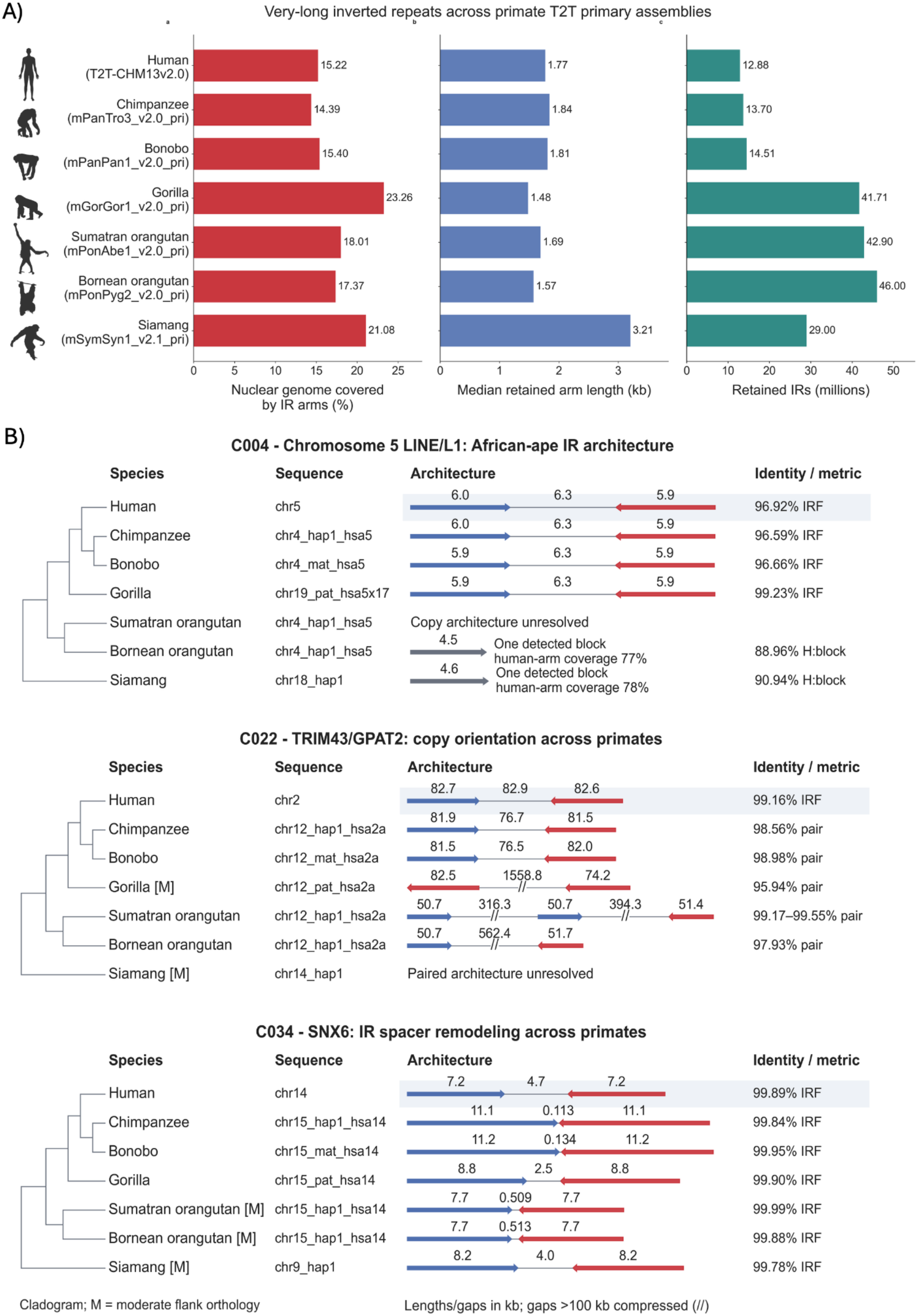
Comparative genomic distribution, structural characteristics, and evolutionary dynamics of inverted repeats across primate species. **A)** Comparison of genome coverage by IR arms, median arm length and total IR calls across the seven primate genomes. **B)** Comparative architecture of three selected IR loci across the seven primate genomes. Arrows indicate sequence orientation, with arm and spacer lengths shown in kilobases. Gaps exceeding 100 kb are compressed. Sequence identities are indicated for the corresponding aligned sequences, and M denotes moderate flank orthology support.

Similar genome-wide coverage, however, does not mean that individual IRs are structurally conserved. We compared selected human IRs associated with HPRC inversions against homologous regions in the six nonhuman assemblies. At C004, an approximately 6-kb inverted repeat was largely preserved in humans, chimpanzees, bonobos, and gorillas, while an equivalent paired structure could not be resolved in orangutans or siamang. C034 showed a different pattern: inverted repeats were found in all seven genomes, but their spacers varied from approximately 100 bp in chimpanzees and bonobos to 4.7 kb in humans (**Fig. 5b**).

Larger structural differences were evident at C022. The approximately 83-kb inverted arms found in humans were also present in chimpanzees and bonobos, but the homologous sequences in gorilla occurred in direct orientation, separated by approximately 1.56 Mb. The orangutan assemblies showed further differences in the orientation and arrangement of homologous copies (**Fig. 5b**). These examples show that similar sequences can retain an inverted configuration while changing in spacing, or occur in different orientations across species. Because the loci were selected for clear structural differences and support from human inversions, they do not establish how frequently such changes occur across ape genomes.

## Discussion

Much of our understanding of inverted-repeat instability comes from short, closely spaced sequences that can form hairpins and cruciforms, and from well-characterized inversion loci. Yet inverted homology extends across much greater genomic distances. We found that IR arms cover 15.2% of the T2T-CHM13 human genome, with a median spacer of 34.6 Mb among detected IRs. This exceeds the 11.73% coverage reported in a recent survey of the same assembly (Fernandez-Luna et al. 2025), despite our stricter minimum arm-length requirement. Because the studies use different search methods and alignment criteria, the difference cannot be attributed solely to improved detection sensitivity. Nevertheless, our findings show that distant inverted sequence relationships are more extensive than previously characterized, providing a broader genomic context for understanding structural variation.

The distribution of long IRs is important when interpreting their association with mutations. IR arms occur predominantly in repetitive and intergenic regions, with particularly strong enrichment for L1 elements and satellite sequences. Such regions differ from the rest of the genome in ways that can influence mutation rates and the detection of structural variants. The modest enrichment of small mutations within IR arms is therefore difficult to attribute specifically to inverted homology. Even an excess of rearrangement breakpoints within IR arms could reflect properties of the surrounding genomic sequence rather than the inverted repeats themselves.

The relationship becomes more specific when both breakpoints of a rearrangement are considered. In cancer structural variants and germline inversions, breakpoints are strongly enriched in opposite arms of the same IR. They also tend to occur at matching positions along the two aligned arms. These observations connect rearrangement boundaries to particular pairs of homologous sequences, rather than simply to regions rich in repetitive DNA. Previous studies have established links between inverted repeats and pathogenic inversions, as well as balanced inversion polymorphisms across the human genome (Porubsky et al. 2022). Our study extends this evidence across a larger catalogue of long-range IRs and shows that the association involves not only which arms contain the breakpoints, but also where the breakpoints occur within them.

One plausible explanation is non-allelic homologous recombination (NAHR) between inverted repeats. Recombination between homologous sequences at different positions on a chromosome can invert the intervening DNA when the sequences are in opposite orientations. This could explain both the enrichment of inversion breakpoints in paired IR arms and their tendency to occur at matching positions. However, these observations do not uniquely identify NAHR as the underlying mechanism. Replication-associated template switching and other homology-dependent repair processes could produce similar rearrangements. Without direct evidence from the molecular junctions, we cannot determine which processes produced individual inversions.

Long-range IRs are also widespread across apes, but their arrangement at individual loci can differ considerably. At some loci, homologous sequences form inverted repeats across several species, although the distance between their arms varies substantially. At others, the corresponding sequences are arranged as inverted repeats in some species and direct repeats in others. These examples show that similar sequences can occur in different arrangements across ape genomes. However, because we examined selected loci in individual assemblies, we cannot determine how frequently these differences occur or which arrangements were ancestral.

Several limitations affect the interpretation of our findings. Chromosome-preserving circular shifts retain aspects of the genomic distribution and clustering of the analyzed intervals, but they do not fully control for local sequence composition, repeat density, segmental duplications, or biases in detecting structural variants within repetitive DNA. A matched comparison of high-identity inverted and direct segmental duplications lacked comparable direct pairs at inversion-associated loci, leaving the contribution of orientation unestimated in that control. Our IR catalogue also contains many overlapping calls that share arm sequence. Merging arm intervals represents the genomic extent of inverted homology while allowing that one segment can have several potential partners. The central challenge is to determine which of these widespread inverted sequence pairs actively contribute to genomic rearrangements, and through what mechanisms.

Together, our findings establish long-range inverted repeats as an extensive component of primate genome architecture. The strong enrichment and positional correspondence of inversion breakpoints within opposite arms of individual IRs support a role for distant inverted homology in genome rearrangements. DW-IRF and the resulting genome-wide catalogues provide a foundation for further investigation of these relationships.

## Methods

### Genome assemblies, repeat discovery and validation

We analyzed nuclear chromosomes 1-22, X and Y in T2T-CHM13v2.0 (hs1, including HG002 T2T-Y) and GRCh38 (hg38), using a native DW-IRF catalogue for each assembly. We converted 1-based inclusive arm coordinates to zero-based half-open intervals and merged overlapping arms. We calculated coverage as unique arm bases divided by the summed chromosome lengths (3,117,275,501 bp in hs1 and 3,088,269,832 bp in hg38). Call-level arm length was the mean of the two arm lengths, and regional coverage used nonoverlapping 1-Mb windows. The mirror-repeat search used the same hs1 reference and reversal without complementation.

Genome-wide IR detection was performed using 7-bp reverse-complementary seeds, with distance-window centers spaced every 2,000 bp, a window half-width of 1,200 bp, and an evidence interval of 1,200 bp. Alignments used a match reward of +2, mismatch and indel penalties of −7, match and indel probability parameters of 80% and 10%, respectively, and a minimum alignment score of 50. Candidate filtering, duplicate caching and chain-based suppression were used to reduce redundant alignments, with additional chain suppression applied in the nonhuman primate searches. IRs with both arms at least 1 kb long were retained without a minimum spacer-length threshold. Identical calls and redundant calls contained within higher- or equally ranked IRs were removed.

For the HG002 Y benchmark, both programs used match, mismatch, and indel scores of +2, −7, and −7, a minimum score of 50, and a maximum repeat length of 100 kb. Single-process IRF used the indicated maximum search distance as the lookback. DW-IRF used a 2,400-bp grid, a 1,200-bp half-window and a 1,200-bp evidence interval. Runs used TACC Vista and Python 3.9.25. We measured wall time for eight-worker DW-IRF across distance settings and for one, two, four, and eight workers at 200 kb. We fitted scaling exponents to completed runs and treated 24-hour timeouts as right-censored.

In synthetic validation, we scored a planted IR as recovered at ≥80% overlap of both truth arms or ≥80% coverage of their union. DW-IRF used a 3,000-bp half-window and a 500-bp minimum scored arm length. We compared runs using one 1,200-bp evidence interval with runs using four native 7-mer intervals (300, 600, 1,200 and 2,400 bp) on the same distance grid. For curated Y loci, we required ≥80% overlap of each reported arm with its respective annotated arm. We merged the qualifying matches within each annotated arm and averaged the covered fractions. GRCh38 annotations were lifted to HG002 T2T-Y. GRCh38 coordinates for palindromes P2-P8 were obtained from Guðmundsdóttir (2023, **Supplementary Table 1**). P1 orientation was assessed independently by comparing sequence from the two references and one Y-bearing assembly per screened individual.

### Genomic context and repeat composition

We intersected the merged arm intervals with the CHM13v2.0 RefSeq GFF3 (GCF_009914755.1) and assembly-matched RepeatMasker annotations. Genic regions were merged gene bodies; intronic sequence excluded exons; and intergenic sequence lay outside annotated genes. Enrichment was the fraction of merged arm bases in an annotation divided by its fraction of nuclear sequence. We shifted the entire arm mask by a random offset within each chromosome (1,000 shifts) while holding annotations fixed. CenSat domains and RepeatMasker satellite annotations were analyzed as distinct tracks.

For Alu, we used the released opposite-strand CHM13 pairs (Fernandez-Luna et al. 2025). We converted the released coordinates to half-open intervals and deduplicated exact-coordinate pairs. For each threshold (≥200 bp and ≥1 kb), we required both coordinate-derived arms to meet the minimum, then recomputed the merged arm union and enrichment against the same nuclear RepeatMasker background. We also evaluated disjoint shorter-arm bins and identity strata, resampling whole chromosomes for 95% intervals.

For L1, we analyzed representatives of overlapping IR pairs using the locus80 catalogue and considered any overlap with exact RepeatMasker fragments from the 15 focal subfamilies. An arm could contribute to several subfamilies, but it entered each focal distribution only once per representative. We recomputed the genomic union at each length cutoff and partitioned the bases by whether they carried the focal annotation. Subfamily-specific unions can overlap. We also compared recent (L1HS and L1PA2–6) and older (L1PA7–16) copies by their mean per-copy fraction overlapping an IR arm. Balancing chromosome, copy length, divergence, CenSat, and segmental duplication overlap reduced the recent-minus-older contrast from 26.24 to 4.30 percentage points (95% CI, 3.59–5.17 for the balanced comparison).

For full-arm sequence validation, we assigned each representative one focal label based on the highest minimum focal coverage across both arms, breaking ties by total focal bases and label. We sampled eight pairs per nonempty subfamily-by-overlap stratum. Qualifying minimap2 alignments were inverted, spanned ≥1 kb on each side, covered ≥50% of each arm, and had ≥80% identity. We classified homology as L1-dominated when at least half the paired columns aligned annotated L1 sequence on both arms. We retained unresolved pairs in the denominator and weighted each stratum by its size divided by its sample size. The design-weighted recent-minus-older contrast was 13.29 percentage points (conservative 95% bounds, −17.88 to 44.46). Unresolved alignments accounted for almost all of the observed differences. The bounds assume uniform within-stratum selection and use a bounded-outcome concentration inequality.

### Human variant cohorts and breakpoint geometry

For TCGA small mutations, we compared pooled event overlap with the genomic fraction covered by native hg38 IR arms. The 32 cancer labels map to 25 tissue groups in this analysis. For somatic copy-number alterations, we analyzed 22,991,924 gain or loss segments in hg38, retaining linked boundary positions and shifting both within sample and chromosome. For linked somatic SVs, we used passing records from paired-BED files. We averaged callset frequencies within tumors before averaging tumors equally. Each circular shift used one offset per callset and chromosome, preserving linked intrachromosomal breakpoint spacing and signs. The overall SV analysis included interchromosomal events. The orientation comparison used intrachromosomal events. For the quality sensitivity, we excluded records flagged IMPRECISE and required both contig mapping-quality fields to be ≥30 (1,280,296 retained events from 5,364 tumors). Each subset had a separately estimated 200-shift null.

For germline SNVs, we counted each passing autosomal non-reference single-base substitution once per position and individual and compared densities per callable base. The null shifted the IR-arm mask within chromosomes. For germline inversions, we used HPRC Release 2 PAV callsets aligned to CHM13v2 (YALE_VARIANT_CALLS_R2, submission 40399FDD-59DE-43D1-B3A3-DFF0C6E64FAC). We excluded the HG002 benchmark and retained passing non-reference autosomal inversions ≥50 bp whose two cuts were confidently callable. We used POS and POS + SVLEN as zero-based cut boundaries, with either IR-arm edge qualifying as an overlap. We shifted each inversion as a linked pair on its chromosome, rejecting offsets that caused it to wrap or placed either cut outside the individual’s confident domain. Frequencies were averaged across individuals. Approximate alleles were grouped using bounded breakpoint distances (100 bp), at least 90% span similarity, and shared overlap of at least 90% of the longest member.

A record was contributed once per breakpoint category, even when several IRs supported the match. To compute the normalized offset *d*, we divided the distance from the outer end of each arm to its breakpoint by that arm’s length and took the absolute difference. We kept the smallest *d* across compatible IR pairs. The arm-edge sensitivity fixed the winning assignment and excluded records with a cut within 10 bp of either arm edge before taking the median per approximate allele.

Primary spatial nulls used 1,000 shifts. Empirical *P* values used the fraction of shifts at least as extreme as observed with a plus-one correction. Tests of within-arm position among paired events used only shifts in which the conditional statistic was defined. Ratio intervals used 5,000 patient-, tumor- or individual-block bootstrap resamples with the null mean fixed.

### Comparative ape assemblies

We analyzed chimpanzee (mPanTro3_v2.0_pri), bonobo (mPanPan1_v2.0_pri), gorilla (mGorGor1_v2.0_pri), Sumatran orangutan (mPonAbe1_v2.0_pri), Bornean orangutan (mPonPyg2_v2.0_pri), and siamang (mSymSyn1_v2.1_pri) primary assemblies (Yoo et al. 2025). Coverage and geometry were summarized in native coordinates using each assembly’s nuclear chromosome lengths. Historical search profiles differed in candidate suppression and maximum search distances.

At selected loci, we tested within-assembly block orientation by sequence alignment. We evaluated copy-level placement separately by mapping 2- and 10-kb local flanks with alternative placements retained. We required unique forward and reciprocal anchors on the expected chromosome, strand and sides of both copies for joint copy assignment.

## Data Availability Statement

The genome-wide inverted repeat catalogues for all eight reference assemblies are available through Zenodo (https://doi.org/10.5281/zenodo.24568340).

## Code Availability Statement

The DW-IRF source code and analysis workflows are available at https://github.com/Georgakopoulos-Soares-lab/DW-IRF.

## Acknowledgements

This work has been supported by the National Institute of General Medical Sciences of the National Institutes of Health [R35GM155468 to I.G.S.]; and start-up funds awarded to I.G.S. The results published here are in whole or in part based upon data generated by The Cancer Genome Atlas managed by the NCI and NHGRI. Information about TCGA can be found at http://cancergenome.nih.gov. The TCGA data used for our study can be accessed through dbGaP (phs000178.v11.p8).

## Author Contribution Statement

A.P., and I.G.S. conceived and designed the study. A.P. developed the software. A.P. and A.N. performed the analyses and visualizations. I.G.S. supervised the study. A.P. and I.G.S wrote the manuscript with help from A.N.

