## Supplementary Information for "Long-range inverted repeats reveal an underappreciated layer of symmetry across primate genomes"

*Corresponding author: [ilias@austin.utexas.edu](mailto:ilias@austin.utexas.edu)

### **Supplementary Results**

#### **Repeat composition and sequence architecture of long inverted repeats**

The enrichment of IR arms in repetitive regions differed substantially among repeat classes. Satellite sequences, retroposons and simple repeats were enriched, whereas DNA transposons were generally depleted (**Supplementary Fig. S1a**). Differences were also evident within individual classes. For example, ERVK elements were enriched despite the modest enrichment of LTR elements as a class, whereas ERVL elements were depleted (**Supplementary Fig. S1b**).

The contrasting representation of L1 and L2 elements was interesting. Although both belong to the LINE class, L1 enrichment was approximately 13-fold greater than that of L2 (**Supplementary Fig. S1b**). L2-dominated IRs also had shorter median arm lengths than L1-dominated IRs (1.30 versus 1.68 kb). The greater evolutionary age and fragmentation of L2 elements may contribute to their reduced representation among long IRs (Oliver and Greene 2011; Roller et al. 2021). Arm length also influenced the representation of Alu elements. In the independent catalogue (Fernandez-Luna et al. 2025), Alu elements were enriched among IRs with shorter arms of 200–399 bp but depleted in longer-arm categories, irrespective of the sequence identity group examined (**Supplementary Fig. S1c**).

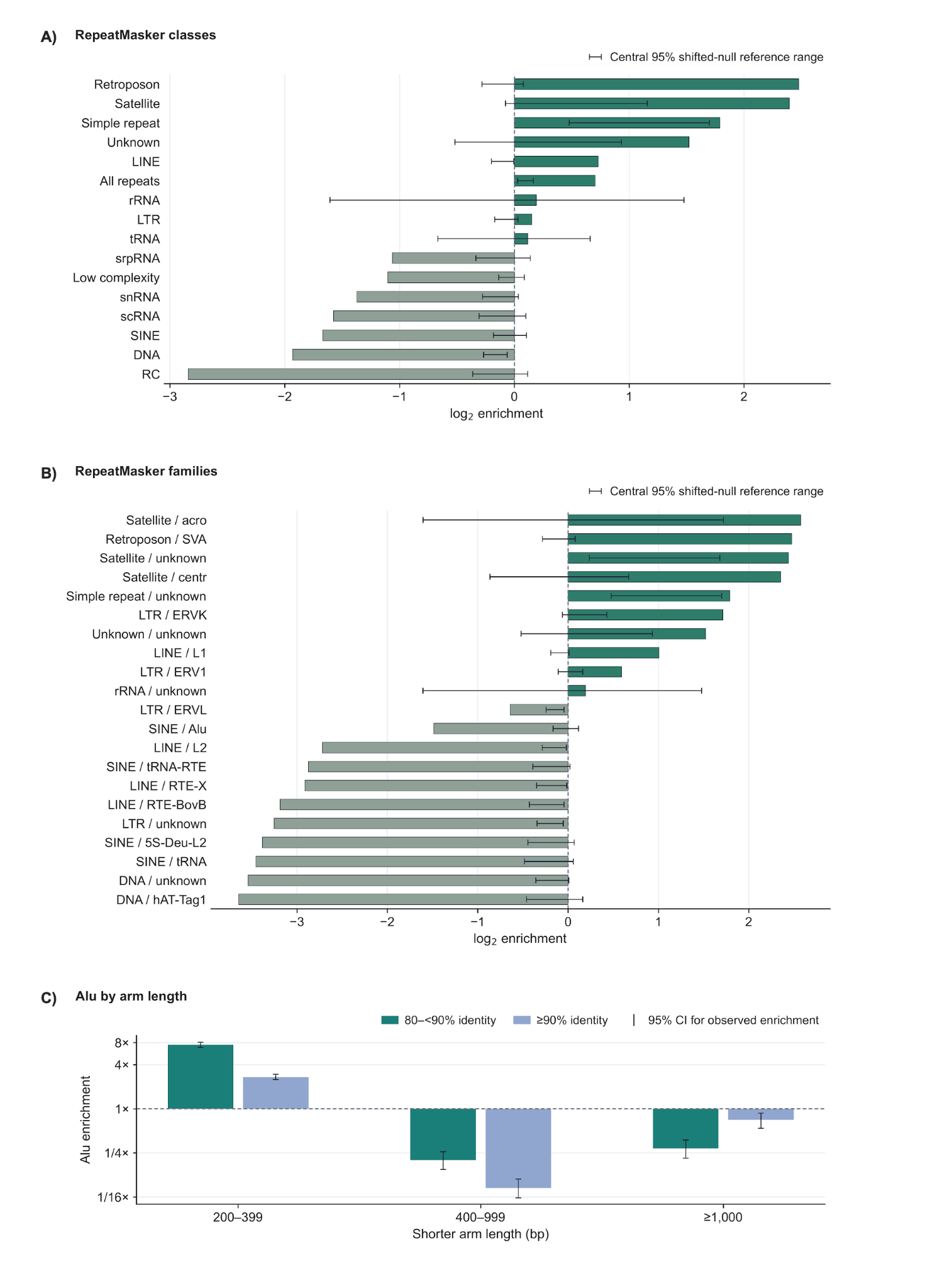
**Supplementary Figure S1. Repeat composition and length-dependent Alu enrichment. (A, B)** Enrichment of RepeatMasker classes **(A)** and selected families **(B)** in the merged T2T-CHM13v2 IR-arm union relative to nuclear genomic representation. Horizontal whiskers show the central 95% reference range from 1,000 chromosome-wise circular shifts. **(C)** Alu enrichment in the independent Fernández-Luna et al. catalogue by shorter-arm length and sequence identity. Black whiskers show 95% chromosome-bootstrap confidence intervals for observed enrichment. Dashed lines mark neutral enrichment.

Given the contrasting representation of L1 and L2, we examined whether IR enrichment varied with the evolutionary age of L1 subfamilies. Enrichment decreased strongly with increasing subfamily age (Spearman ρ = −0.979), a relationship that persisted after excluding CenSat regions or segmental duplications (**Supplementary Fig. S2a**). IR arms covered approximately twice as much of the annotated sequence per copy in recent L1 subfamilies as in older subfamilies. This difference was substantially reduced after accounting for copy length, sequence divergence and genomic context (**Supplementary Fig. S2b**). Sequence comparisons between copies of the same subfamily revealed greater detectable homology among recent L1 elements in both direct and inverted orientations (**Supplementary Fig. S2c**). Together, these findings suggest that the preservation of homologous sequence contributes to the preferential representation of younger L1 elements within long IRs.

The genomic coverage of L1-associated arms extended well beyond the scale of individual L1 elements. For L1PA16, arms of at most 5 kb accounted for more than 90% of arm occurrences but less than 10% of their unique genomic coverage (**Supplementary Fig. S2d**). Thus, relatively few longer arms contributed much of the genomic sequence covered by these IRs. Full-arm alignments identified L1-dominated homology among both recent and older subfamilies, although the difference between age groups remained unresolved.

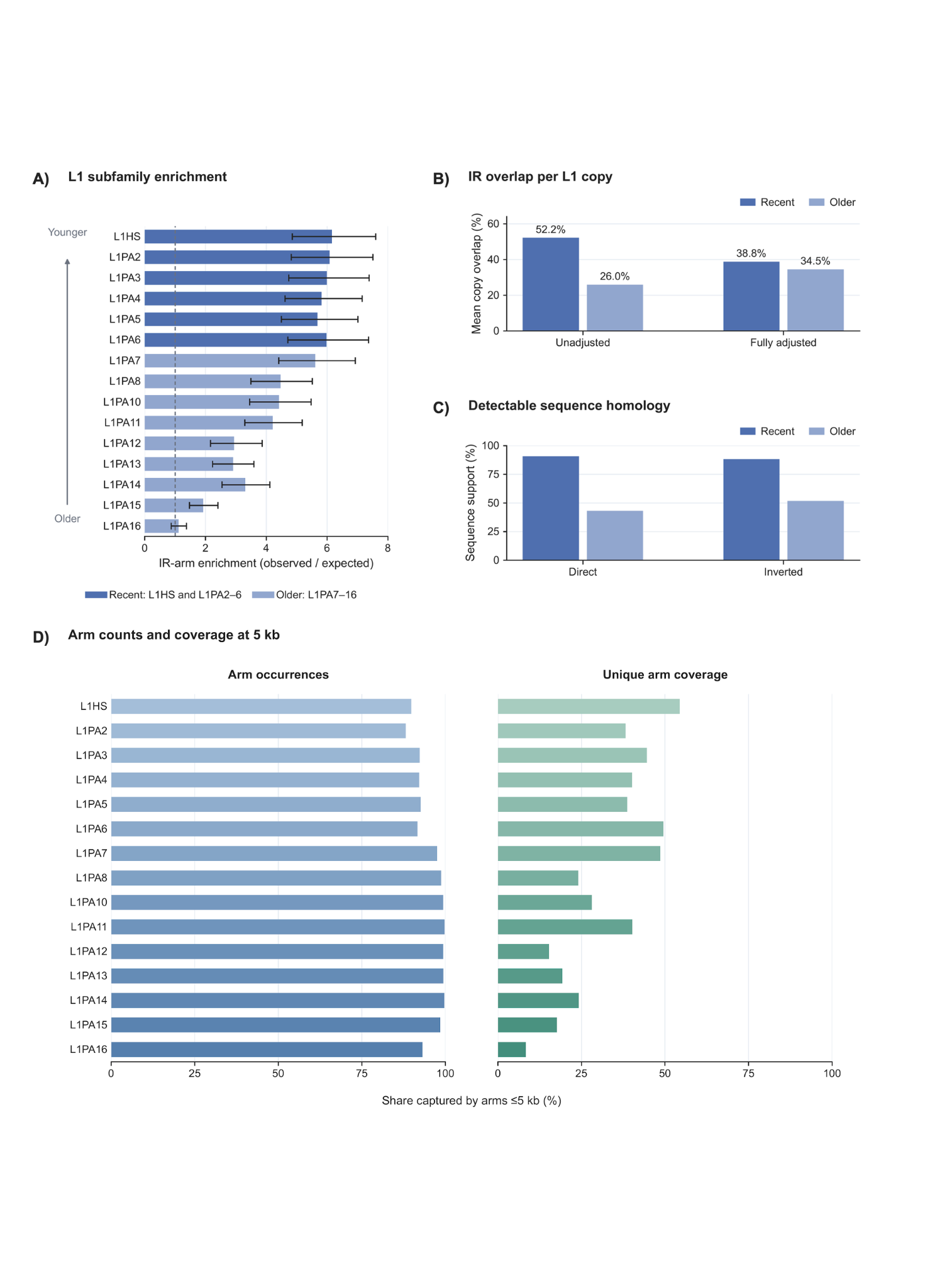
**Supplementary Figure S2. L1 subfamily age, IR overlap and arm length. (A)** IR-arm enrichment for 15 L1 subfamilies ordered by relative lineage age, with 95% chromosome-bootstrap confidence intervals. Recent subfamilies include L1HS and L1PA2–6. Older subfamilies are L1PA7–16. **(B)** Mean percentage of annotated sequence covered by IR arms per L1 copy, before and after balancing chromosome, copy length, sequence divergence, CenSat overlap and segmental duplication overlap in shared strata. **(C)** Design-weighted percentages of direct and inverted pair opportunities with detectable sequence homology. **(D)** For each subfamily, the percentage of associated arm occurrences with full-arm length ≤5 kb and the percentage of total unique associated arm coverage captured by those arms. The coverage calculation counts each genomic base once within a subfamily. Paler bars indicate younger subfamilies.

#### **Statistical normalization and specificity of paired-arm associations**

The probability that two linked rearrangement breakpoints occur in opposite arms of the same IR depends not only on IR-arm coverage but also on the separation of the breakpoints and repeat arms. We therefore used spatial null models that preserved chromosome assignment and rearrangement length, additionally accounting for breakpoint callability in the primary germline inversion analysis.

To examine whether the association with CNA boundaries depended on the specific pairing of IR arms, we reassigned right arms among candidates with similar lengths and genomic separations while retaining arm locations and CNA boundaries. Same-IR CNA segments remained enriched under this alternative null model (1.16-fold, empirical P = 0.005), with the strongest enrichment among segments of 10–50 Mb (4.34-fold). The fraction of paired boundaries with a positional discrepancy of at most 5% of arm length was more than twice that expected after arm reassignment. These findings support a contribution of specific IR-arm pairing beyond the genomic locations of individual arms, although the null models do not fully account for other properties of repetitive regions.

#### **Germline inversion associations across callability criteria and variant callsets**

Across 231 HPRC individuals, confidently callable sequence was less prevalent within IR arms than elsewhere in the genome (**Supplementary Fig. S3a**). We therefore examined whether restricting the HPRC analysis to inversions with two confidently callable breakpoints influenced the observed association. The proportion of inversions with breakpoints in opposite arms of the same IR remained similar across all three breakpoint-confidence categories (**Supplementary Fig. S3b**). Including all PASS inversion records yielded a paired-arm frequency of approximately 53% per individual, corresponding to 257-fold enrichment relative to the whole-autosome spatial null (empirical P = 0.001).

We also examined whether recurrent inversions or breakpoints coinciding with arm boundaries contributed to the observed positional correspondence. Weighting approximate inversion alleles equally increased the median positional discrepancy, although it remained below 5% of arm length. Excluding breakpoints within 10 bp of arm boundaries had little effect on either the record-level or allele-level estimates (**Supplementary Fig. S3c**).

To assess whether the association extended beyond assembly-based variant detection, we examined inversions identified by Sniffles2 from PacBio HiFi reads across the same HPRC individuals, as well as inversion calls from Genomic Answers for Kids (GA4K) and Jung et al. 2025. Although paired-arm frequencies were lower in these callsets than in the assembly-based HPRC catalogue (**Supplementary Fig. S3d**), each exhibited more than 100-fold enrichment relative to its corresponding spatial null (**Supplementary Fig. S3e**). The association was therefore evident across different cohorts and variant detection approaches, although the Jung et al. result was based on four paired inversions among 45 calls.

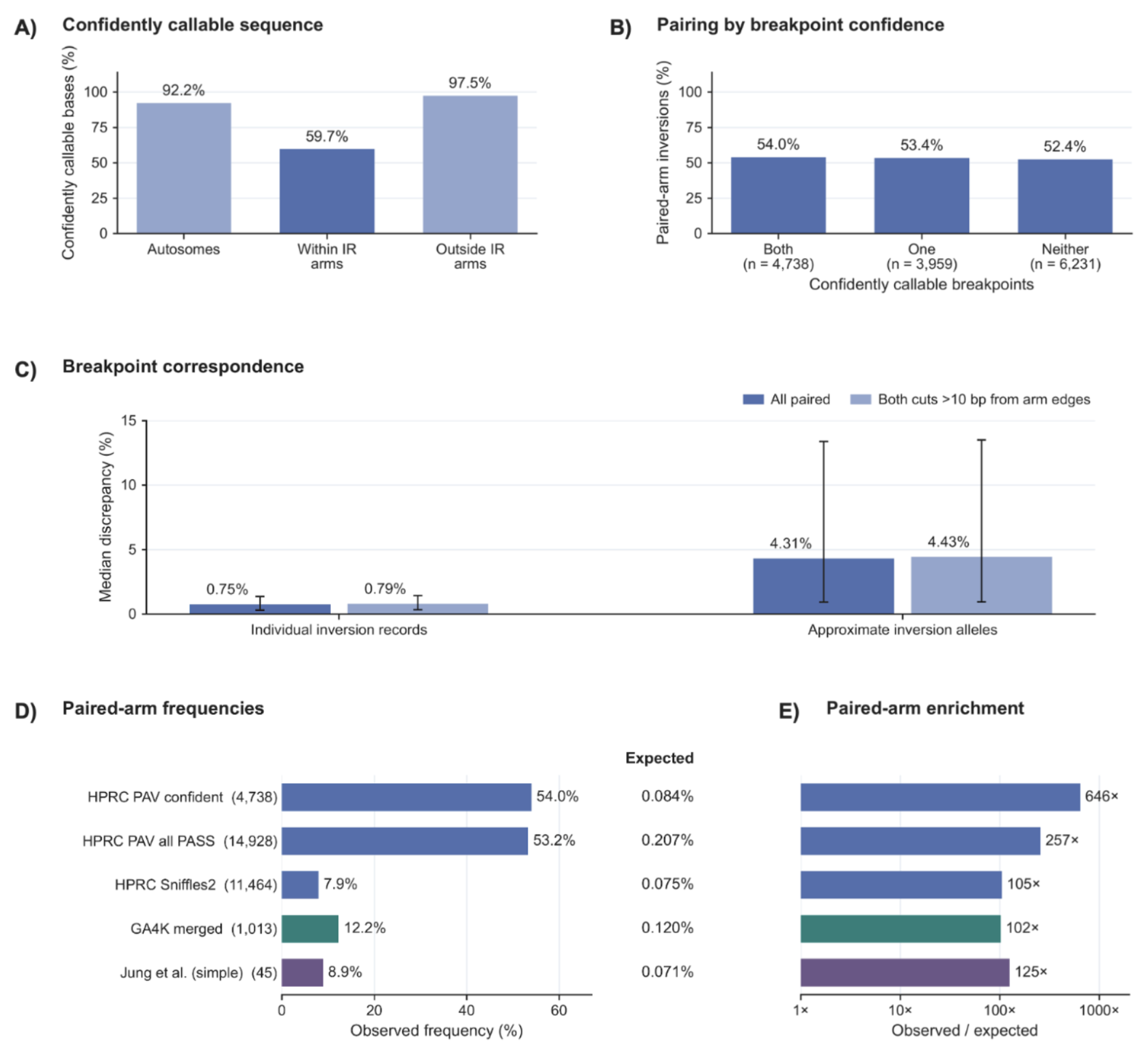

**Supplementary Figure S3. Germline inversion associations across breakpoint-confidence criteria and callsets. (A)** Mean fraction of confidently callable autosomal bases across 231 HPRC individuals. **(B)** Individual-mean percentage of PASS PAV inversions with breakpoints on opposite arms of the same IR, stratified by the number of confidently callable breakpoints. Counts are inversion records. **(C)** Median normalized offset discrepancy in the both-confident paired-arm cohort, calculated across individual records or with equal weight per approximate allele, before and after excluding records with either cut within 10 bp of an arm edge. Whiskers show 95% whole-chromosome bootstrap confidence intervals. **(D)** Observed and spatial-null mean paired-arm frequencies. HPRC values weight individuals equally, and GA4K and Jung et al. values use record-level frequencies. The confident PAV subset is included in all PASS. **(E)** Observed frequency divided by the corresponding spatial-null mean, using the non-wrapping Sniffles2 null.

#### **Evolutionary and comparative characteristics of inverted repeats**

Although gene bodies were generally depleted of long IRs, IR-arm coverage within genes of primate origin was 1.70 times the expectation from chromosome-preserving shifts, whereas all older gene categories were depleted (**Supplementary Fig. S4a**). Genes of mammalian and primate origin were generally shorter than those of earlier evolutionary origin (**Supplementary Fig. S4b**). After accounting for gene-body length, the odds of IR overlap were 12.7-fold higher for genes of primate origin than for genes of ancient origin. The age of these genes, however, does not establish the age of the overlapping IRs.

We also examined whether IR arms differed from their intervening spacers in evolutionary sequence conservation. Among IRs located within genes, the arms consistently exhibited lower mean phyloP scores than their corresponding spacers across primate, mammalian and vertebrate alignments (**Supplementary Fig. S4c**). A similar pattern was observed when comparing IR arms with the remainder of the genome.

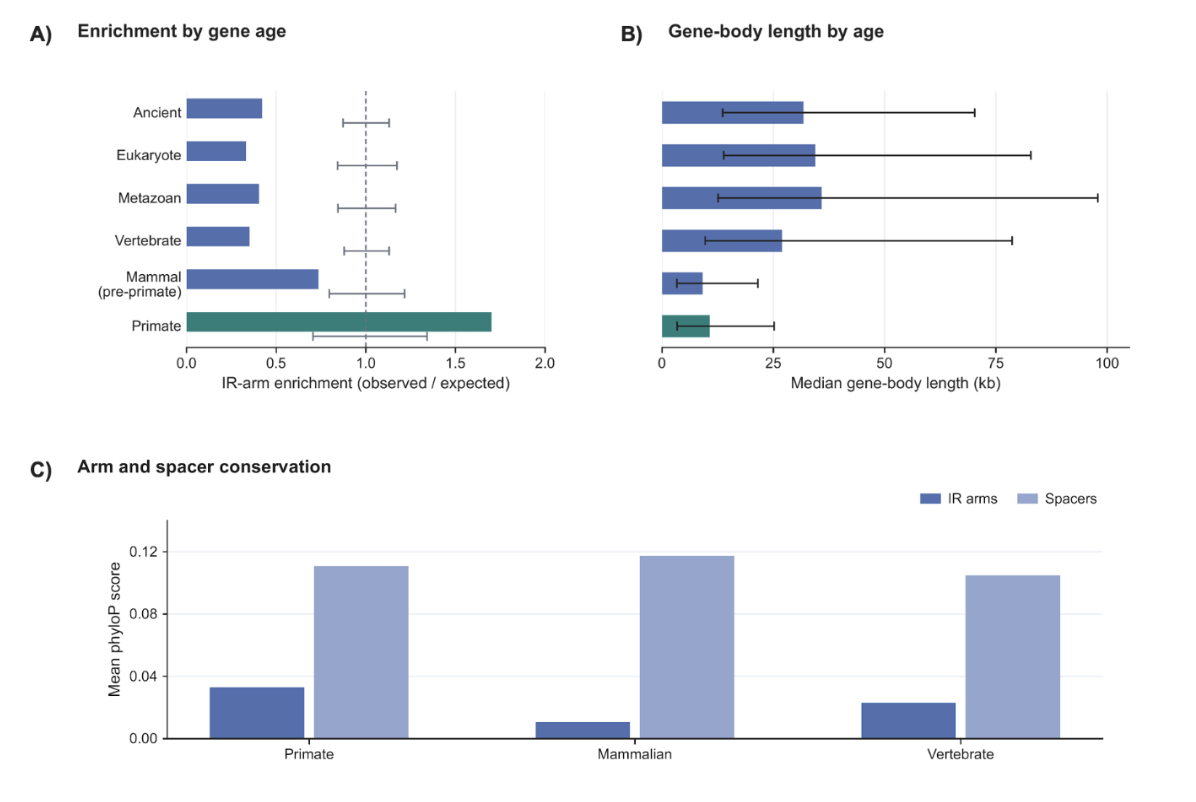
**Supplementary Figure S4. Gene evolutionary age and sequence conservation of IR-associated regions. (A)** Observed-to-expected gene-body base-pair overlap with IR arms by protein-coding gene age. Gray whiskers show the central 95% circular-shift reference range divided by the null mean. **(B)** Median gene-body lengths and interquartile ranges in the same age order. **(C)** Mean phyloP scores for IR arms and spacers across 16,134 within-gene IR loci with shared scored positions across the 17-way primate, 241-way mammalian and 100-way vertebrate tracks.

Across the seven ape assemblies, the Y chromosome had the highest IR-arm coverage (**Supplementary Fig. S5a**). Most IRs had arms a few kilobases long, but the siamang catalogue contained a particularly prominent tail of longer arms (**Supplementary Fig. S5b**). Spacer lengths also differed among assemblies, with IRs in orangutans typically having shorter spacers than those in humans, chimpanzees and bonobos (**Supplementary Fig. S5c**). These differences describe the detected IR catalogues, whose search configurations were not identical across assemblies. Reciprocal mapping of flanking sequences further revealed that individual repeat copies could often not be resolved unambiguously in multicopy regions, even where homologous arrangements were identified across species.

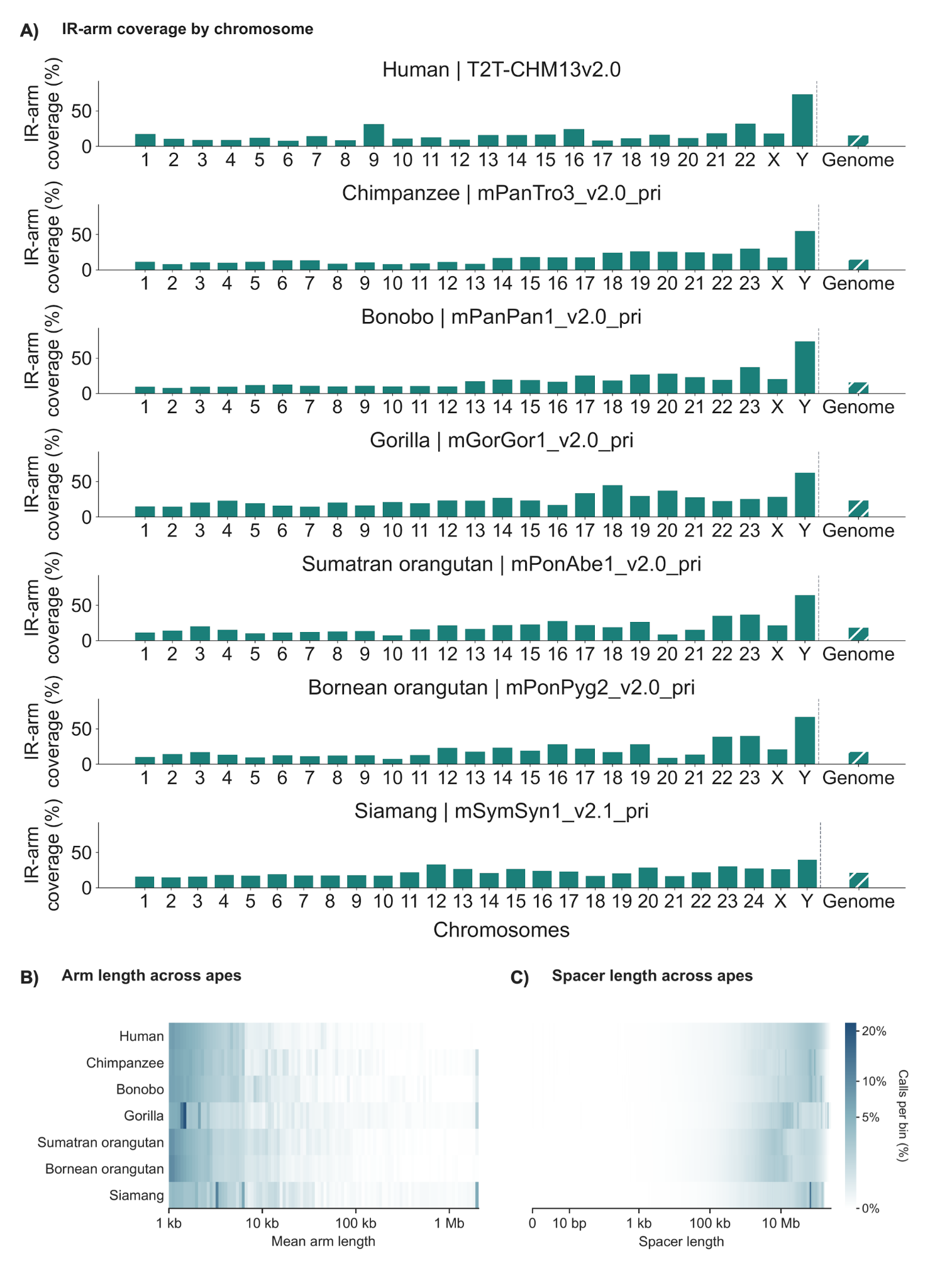
**Supplementary Figure S5. Chromosome coverage and IR length distributions across ape genomes.** (A) Percentage of each chromosome covered by the merged IR arm union, shown in the native chromosome order of each assembly. Hatched bars show whole-nuclear-genome coverage. (B) Mean arm length and (C) spacer length per retained IR call. The heatmaps share the species order and color scale. Color shows the fraction of retained calls in each bin within that assembly. Bin boundaries are shared across assemblies within each metric.

### **Supplementary Methods**

#### **Repeat subfamily age and sequence architecture**

L1 subfamilies were ordered according to their relative evolutionary ages (Khan et al. 2006). Analyses were restricted to 15 annotated subfamilies spanning L1HS and L1PA2–16. For each subfamily, enrichment was calculated as its representation within the merged IR-arm union relative to its genomic representation. Confidence intervals were estimated using 5,000 chromosome-bootstrap replicates.

To account for differences in the characteristics of individual L1 copies, we grouped recent (L1HS and L1PA2–6) and older (L1PA7–16) annotations according to chromosome, annotated copy length, sequence divergence and overlap with CenSat regions and segmental duplications. Comparisons were restricted to strata containing copies from both age groups, with stratum weights proportional to the harmonic overlap of the two group sizes.

For sequence-level comparisons, nonoverlapping pairs of same-subfamily L1 copies with lengths of at least 1 kb and separations of at least 10 kb were sampled within chromosomes. Alignments were required to span at least 1 kb, exhibit at least 80% sequence identity and support the corresponding direct or inverted orientation. Estimates were weighted according to the number of eligible copy pairs represented by each sampled subfamily and orientation.

For each L1 subfamily, the contribution of arms of at most 5 kb was calculated as their fraction of all associated arm occurrences and as their merged genomic coverage divided by the merged coverage of all associated arms.

Full-arm sequence validation was performed on 360 representative IR pairs, sampled across L1 subfamilies and focal annotation occupancy categories. Alignments were classified as L1-dominated when at least 50% of paired alignment columns overlapped L1 annotations on both arms. Estimates were weighted according to the population size of each sampling stratum, and uncertainty intervals were calculated using conservative stratified concentration bounds.

#### **IR-arm partner reassignment**

To examine the contribution of specific arm pairings to CNA breakpoint associations, we generated 200 randomized IR catalogues by reassigning right arms among candidates on the same chromosome with similar right-arm lengths and downstream separations. Candidate eligibility was determined using logarithmic length and separation bins. Arm coordinates and observed CNA boundaries remained unchanged, and right arms could be reused across different pairs. Breakpoint overlap and normalized positional discrepancy were recalculated for each randomized catalogue.

#### **Additional germline inversion analyses**

The broader HPRC inversion analysis retained autosomal PASS inversion records with non-reference genotypes and lengths of at least 50 bp, irrespective of breakpoint confidence. Randomized placements preserved chromosome assignment and inversion length without requiring both breakpoints to occur within the confidently callable regions of each individual.

To evaluate the influence of IR-arm boundaries on positional correspondence, we retained the original IR assignment for each paired inversion and excluded records with either breakpoint within 10 bp of an arm boundary. Positional discrepancies were calculated at the individual-record and approximate-allele levels. Confidence intervals for these descriptive statistics were estimated using 5,000 whole-chromosome bootstrap replicates.

Read-based inversions were obtained from HPRC Release 2 variant calls generated using Sniffles2 v2.5.3. Analyses retained autosomal PASS inversions with non-reference genotypes, lengths of at least 50 bp and valid read-support information. Breakpoints were defined using the reported POS and END coordinates in accordance with the caller's coordinate convention. Circular and non-wrapping spatial null models were each evaluated using 1,000 iterations while preserving chromosome assignment and breakpoint separation.

Additional inversion coordinates were obtained from GA4K and Jung et al. (2025). The primary GA4K analysis used nonredundant merged rare inversion calls, while the 100,000 Genomes Project analysis used manually reviewed simple inversion calls. Breakpoint associations were evaluated against the native hg38 IR catalogue using 1,000 linked-breakpoint shifts.

#### **Gene evolutionary age**

Human gene evolutionary age annotations were obtained from Stein and Hoshen (2021), mapped to current HGNC identifiers and linked to RefSeq gene annotations in T2T-CHM13v2. Genes with ambiguous mappings or conflicting age assignments were excluded. The primary analysis included 18,933 protein-coding genes classified into six broad evolutionary categories: ancient, eukaryotic, metazoan, vertebrate, mammalian before primates, and primate.

Gene-body intervals were merged separately within each category, and their overlap with the IR-arm union was compared with 1,000 chromosome-preserving circular shifts. Empirical two-sided P values were adjusted across the six categories using the Benjamini–Hochberg procedure. At the individual-gene level, logistic regression was used to examine the association between evolutionary age and IR overlap while accounting for the logarithm of gene-body length.

#### **Evolutionary sequence conservation**

Sequence conservation was assessed using hg38 phyloP scores derived from 17-way primate, 241-way mammalian and 100-way vertebrate genome alignments. For each IR located within a gene, mean conservation scores across both arms were compared with those of its intervening spacer. The primary comparison required at least 50% coverage by finite scores separately within both arms and the spacer and used genomic positions scored across all three conservation tracks. Differences were averaged across eligible IRs, and confidence intervals were estimated using 10,000 gene-block bootstrap replicates.
